# A Prototype Lateral Flow Assay for Detecting Thermal Stress in Corals

**DOI:** 10.64898/2026.11.27.769727

**Authors:** Miriam Arroyo, Erin E. Chille, Timothy G. Stephens, Shrinivas Nandi, Michael J. Gerdes, Debashish Bhattacharya

## Abstract

Harm-mitigation and management of coral reefs is hampered by the inability to generate sophisticated health-related data in a rapid and cost-effective manner. Here we describe the development of a semi-quantitative coral-specific lateral flow assay (LFA). Like the widespread COVID-19 test, we expect that development of testing platforms will enable population-level insights for coral reef management. The prototype was built on the foundation of multiomics data generated from previous Hawaiian rice coral *Montipora capitata* work that showed phenylalanine-4-hydroxylase (PAH), 4-hydroxyphenylpyruvate dioxygenase (HPPD), and homogentisate 1,2-dioxygenase (HGD) to increase in relative abundance under heat stress. These proteins are involved in phenylalanine hydroxylation and tyrosine degradation, which are broadly conserved energy deprivation responses in animals. We targeted HPPD for monoclonal antibody and LFA development, with validation using HPPD peptide standards. Testing was done using multispecies ambient and heat-stressed coral protein extracts, along with a comparison to protein quantification gold standard methods. Although the approach we took showed promise, we noted several limitations that need to be addressed in future work. Most important is the high genetic divergence among coral species that likely impacts test effectiveness and generality and the need for large amounts of tissue for test validation. Based on our findings, we posit that coral LFAs for health monitoring will prove more robust when targeting a single, high-value biomarker that exhibits a (near) presence-absence distribution to enhance signal detection. We discuss this and other aspects of LFA development and deployment with the goal of enhancing marine resource conservation and monitoring.

## Introduction

### The need for coral health diagnostic tools

Anthropogenic climate change poses an existential threat to many coastal communities due to the potential loss of critical ecosystems ^1^. These include coral reefs that prevent erosion, buffer storm surges, and support local economies through the provision of food, jobs, and tourism revenue ^2,3^. Climate change effects, such as rising seawater temperatures, have led to frequent and intense events of coral reef “bleaching”, which is the transition from pigmented coral tissue to a ghostly white appearance in colonies, and often affecting entire reefs (**Figure 1**). This absence of color is due to the loss of pigments or outright expulsion of algal symbionts in the Symbiodiniaceae family. These algae provide most of the coral host’s required energy for survival through transferred photosynthates and other nutrients ^4–7^. A myriad of local and regional stressors (e.g., pollution due to human activity, overfishing, sedimentation due to coastal development, and ocean acidification) also contribute to declines in wild coral fecundity and reproductive capacity, either by reducing breeding populations of adult corals or by directly disrupting critical processes for sexual reproduction and early coral larvae development ^8–11^. Whether correlated with an increase in bleaching and stress for the corals or to increased virulence for the pathogens, an increase in mortality-causing diseases has also been linked to the rise in seawater temperatures ^12,13^. Changing climate conditions and their related effects on corals, through a variety of stressors, therefore threaten the long-term health of these ecologically critical and biodiverse ecosystems ^14–17^. Increasing coral reef degradation has garnered the interest of governments, conservationists, and researchers worldwide to develop sustainable solutions to the climate crisis that empower local communities to manage reefs without restricting access to their resources ^18–20^. As conservation efforts have expanded to restoration and research in the field, the need has increased for more specific monitoring systems that take genomic and molecular methods into account. Identified biomarkers of interest could aid in rapid and more standardized measurements of coral health but generally have not been pursued past the discovery phase ^21,22^, thereby limiting their impact.

**Figure 1.**
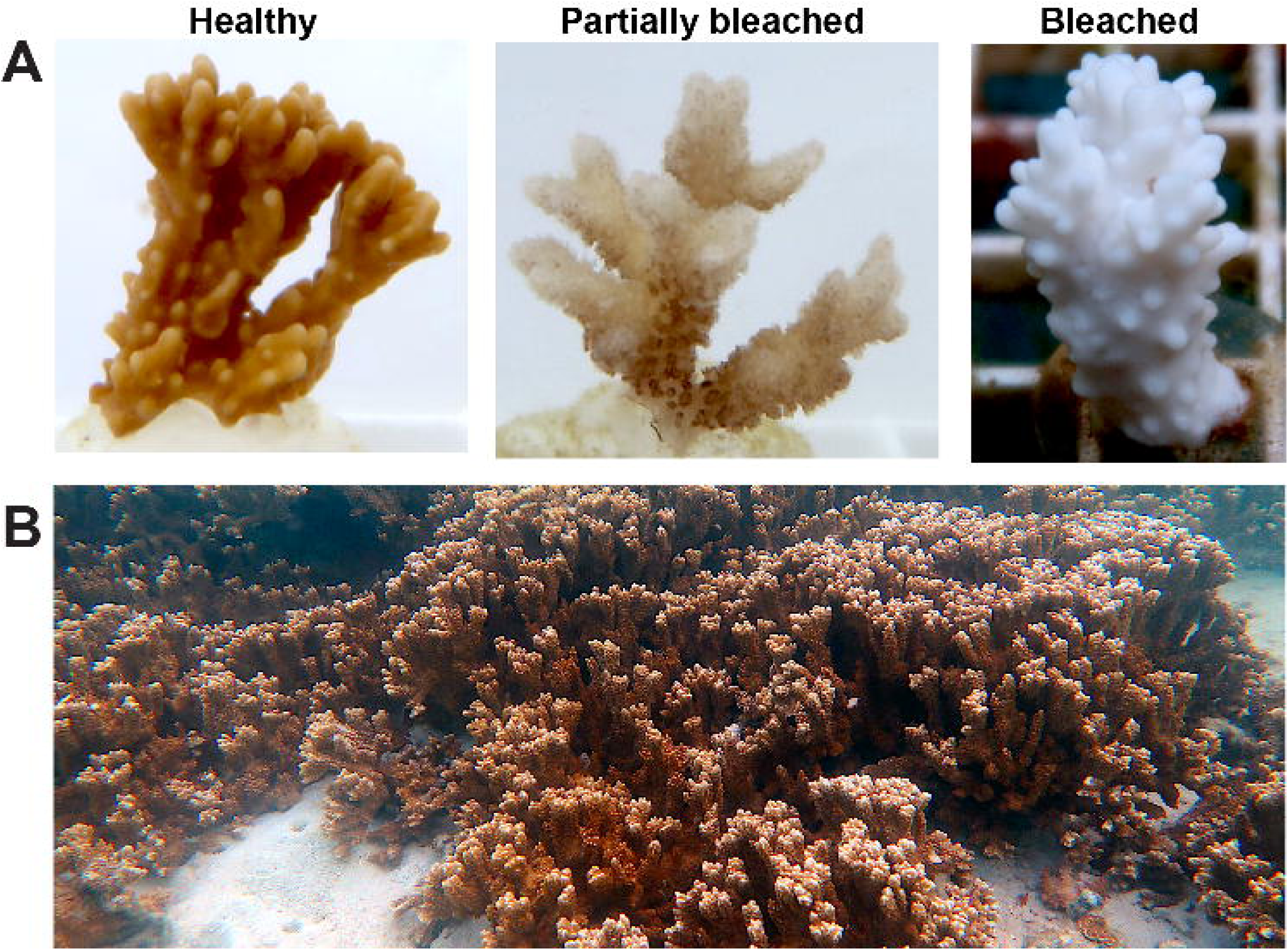
Coral bleaching leads to loss of color in reef populations. A) Images of tank-maintained *M. capitata* colony fragments that were exposed to high heat stress and are, from left to right, in a healthy state prior to stress exposure, partially bleached, and fully bleached. B) A healthy *M. capitata* reef in waters off O ahu, Hawai i.

There is therefore a need to translate scientific findings into validated, cost-effective, and practical diagnostic tools to aid conservation efforts. Currently deployed methods to generate population or community-level data about coral health include color score (i.e., the appearance of coral colonies based on extent of algal pigmentation), the Community In situ Metabolism device (CISME Instruments, LLC), grafting-based genotypic diversity assay, and the Fluorescence Imaging System (FluorIS) for recruitment detection ^23–26^. Many of these methods aim at lower cost and portable solutions yet still require benchmarking at the population level or validation in different species. Both these factors can greatly impact the utility and generality of different molecular biomarkers ^21,27^.

### Challenges associated with coral biomarker identification

The phenotype of an organism is the result of complex interactions between many interconnected biological processes, such as genome structure, mutations in specific genes, regulation of gene expression and protein production, the surrounding microenvironment, and epigenetics ^27–30^. Scleractinian corals exhibit a vast diversity in life history and molecular responses reflecting their long evolutionary history, with the emergence of their most recent common ancestor occurring ∼ 405 to 519 Ma ^31^. However, differences are also frequently observed within the same species due to variation in ecological and environmental context experienced during their lifespan ^32,33^. These, often confounding aspects, are exacerbated in corals because they exist as holobionts, which is the community of organisms comprising the cnidarian animal host and associated microbiome, that includes the algal symbionts, bacterial and archaeal cells, viruses, fungi, and other microorganisms ^34,35^. Holobiont biodiversity has complicated the discovery of universal molecular biomarkers for addressing coral health diagnostics ^21^.

In past work, our team utilized multiomics to identify putative biomarkers of coral heat stress, focusing initially on the stress resilient and widespread Hawaiian rice coral, *Montipora capitata* ^36–39^. Consistent results from proteomic, transcriptomic, and metabolomic data identified the critical role (i.e., upregulation/increased abundance) of phenylalanine hydroxylation and tyrosine degradation in this species under heat stress ^30,38–40^ (**Figure 2**). These results offered the opportunity to adapt human health-based diagnostic tools to a coral model. Below we describe: (1) the multiomics data used to identify the heat stress response pathway in *M. capitata*; (2) the selection of the optimal target for polyclonal (pAB) and monoclonal (mAB) antibody production for incorporation into a lateral flow assay (LFA); (3) the validation of the assay using dose response curves of a screening peptide or total coral protein extracts from both ambient and heat-treated coral samples of a variety of *Acropora* species to assess viability of the LFA in different species.

## Materials and Methods

### Experimental design and collection of Hawaiian coral samples for multiomic analysis

The methods used for *M. capitata* sample collection and heat stress exposure, followed by proteomics, transcriptomics, and metabolomic analysis have been previously described in detail ^38,39^ and are briefly presented in the **Supplemental Text**. Samples from a colony of *M. capitata* (MC-289) were collected from Kāne‘ohe Bay, Hawaii, and fragmented into 30 nubbins to allow for three replicates x five timepoints for two treatment conditions. The nubbins were then randomly distributed into six different tanks, all with a consistent flow of water from the bay. The tanks were allowed to acclimate to an ambient temperature of 27.5 for 5 days. Three control tanks remained at this temperature throughout, whereas the other three experimental or heat-treated tanks were increased in temperature by 0.4 every 2 days for a total of 9 days until they reached a range between 30.5-31.0, an observed temperature associated with natural bleaching events in Kāne‘ohe Bay ^41^. The tanks were then held at this temperature for an additional 16 days until the end of the experiment. Fragments were collected at five time points but only three timepoints were analyzed; TP1 (after the temperature ramp-up was completed), TP3 (onset of bleaching or 13 days post TP1), and TP5 (on the last experimental day or 17 days post TP1). The onset of bleaching was determined through the monitoring of color scores using photographs of the samples that were compared to a red/blue/green (RBG) color standard. The RBG values from the coral photographs were extracted in ImageJ and normalized to determine a “bleaching score”. Color scores converged to roughly the same value once the bleaching became pronounced because white contains expression of all colors in the visible spectrum. All of the samples were collected and then quickly flash frozen in liquid nitrogen and stored at -80 until processing. Three separate nubbins from the same colonies originally collected were also collected and immediately flash frozen, designated as “field samples”.

**Figure 2.**
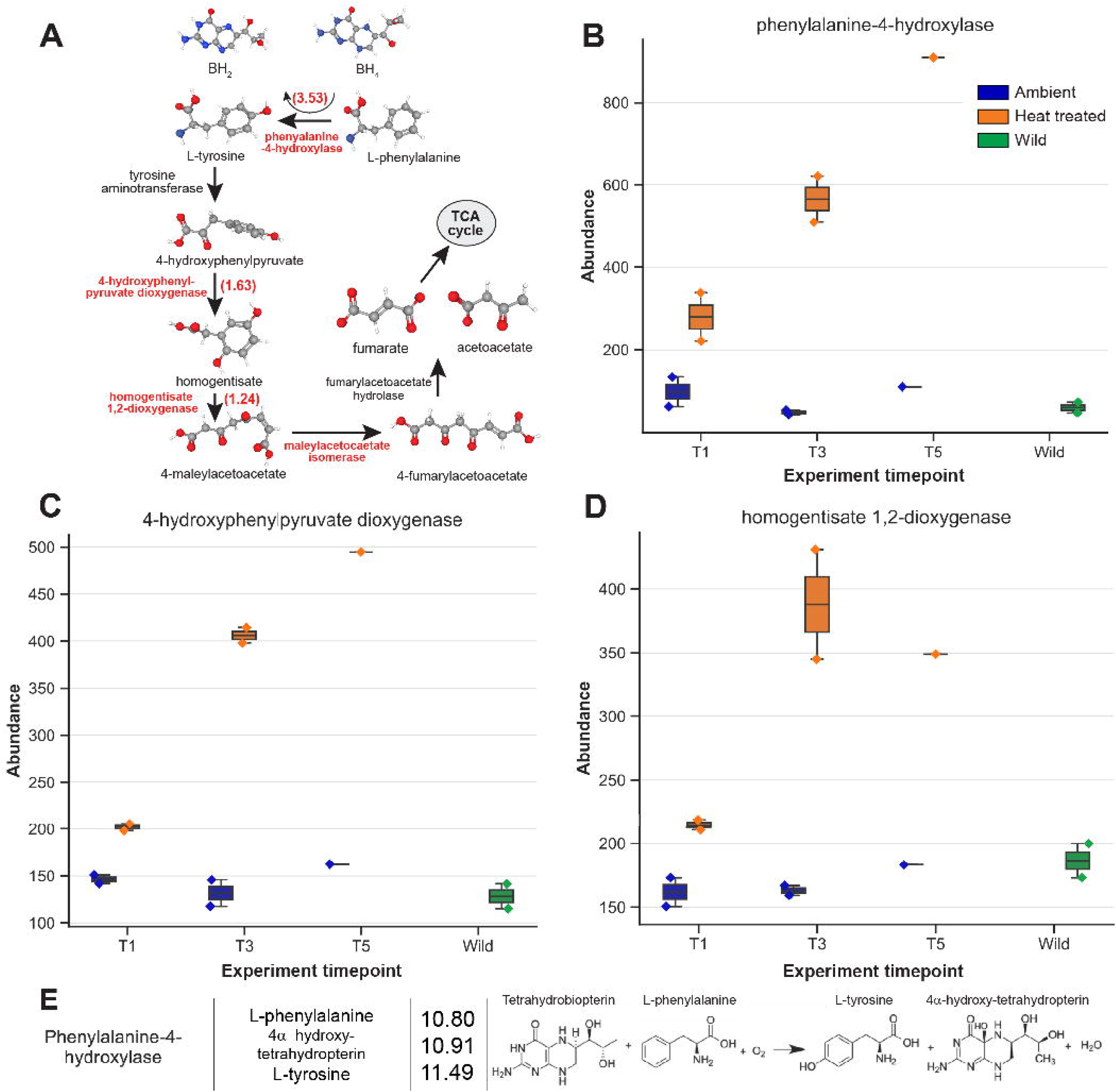
Proteomic response of a *M. capitata* genotype to heat stress when compared to samples held in ambient conditions across three timepoints and field samples. A) The phenylalanine hydroxylation and tyrosine degradation stress response pathway with identified increases in abundance from previous proteomic analysis. Three proteins are highlighted: phenylalanine-4-hydroxylase (PAH), 4-hydroxyphenylpyruvate dioxygenase (HPPD), and homogentisate 1,2-dioxygenase (HGD), with their corresponding fold changes shown in red text. B-D) Proteomic data highlighting the abundance changes from the previously mentioned proteins. Blue boxes represent samples kept at ambient temperature (27.5), orange boxes represent samples that underwent high temperature stress (30.5-31.0), and green boxes represent samples from the same genotype collected from the field and immediately frozen. E) Metabolite Annotation and Gene Integration (MAGI) analysis of the *M. capitata* genome and metabolomic data collected from the same corals samples as the proteomic data collection. The MAGI scores represent the consensus between metabolite identifications and gene annotation for three metabolites in the pathway: L-phenylalanine, 4a-hydroxy-tetrahydropterin, and L-tyrosine and the PAH protein.

### Coral tank experimental design and protein extraction for LFA test samples

Coral samples used to test the LFA strips were independent of the Hawaiian work that resulted in the selection of the HPPD antigen. This was due to limited tissue availability from wild corals, which is a common issue in the coral field and reflects the need to minimize colony harm. Long term aquaculture corals were used for broad species testing. All coral samples were healed 2-3 inch nubbins from mature colonies and maintained for over 1 year in captive conditions. *Montipora digitata*, tested in the first LFA trial, was maintained for 4 weeks in a 600-gallon multi-tank system with a salinity of 35 ppt, 425 ppm of calcium, an alkalinity of 9-10 dKH, and a temperature of 26.1°C. Meanwhile, the three species of *Acropora* (*Acropora youngei*, *Acropora muricata*, and *Acropora tenuis*) that were utilized in all subsequent LFA coral trials and the western blot comparison, were maintained in 20 gallon tanks at 25.7°C with a salinity of 35ppt, 450ppm of calcium, and alkalinity of 8.5dKH and filtered with live rock and protein skimming. To induce thermal stress with the *Acropora* species, water temperature was increased to 33.3°C for 1 week. Samples were collected and snap frozen on dry ice and stored at -80°C. For protein extractions, RIPA lysis buffer was prepared using 50mM of Tris-HCl (pH 7.4), 150mM of NaCl, 1% SDS, with 1 cOmplete mini EDTA-free tablet (Roche, 04693159001) dissolved into 10ml of prepared buffer. The samples were removed from -80°C and kept on dry ice until processing. Each coral sample was individually sprayed in 1 second bursts into an autoclaved mortar with a cordless Waterpik water flosser until the coral fragment became white and all tissue was removed. The samples were then transferred to pre-weighed 50ml conical tubes and centrifuged at 3000 rpm for 3min. The liquid was decanted and the 50ml conical tubes and the weights were noted once again. The pellets were resuspended with 500µl of RIPA lysis buffer and transferred to a 2mL 0.5mm silica bead tube. The samples were vortexed for 5sec to ensure homogeneity and incubated on ice for 30min before centrifugation at 10,000 rcf for 10min and the supernatant was transferred to new tube. The Bicinchoninic Acid Assay (BCA) method was utilized to quantitate the total protein concentration in all coral extractions to allow for sample normalization. The Pierce BCA protein assay kit and protocol were used (Thermo Fisher, 23225) with readout on an Azure Ao Microplate Reader at 562nm. The concentrations were determined using internal machine algorithms and standard fit curve.

### Validation of biomarker gene model structure and expression

Gene models were validated with the *M. capitata* V3 reference genome to ensure that they were free from any obvious miss-predicted exon/intron boundaries, stop/start sites, alternative splice forms, misassemblies in the reference genome, or the existence of homologs that might cause cross-binding. All trimmed RNA-seq reads from Williams, Pathmanathan, et al., 2021 were aligned separately against the reference genome using HISAT2 v2.2.1 ^42^, with the resulting BAM files coordinate sorted and merged into a single file using SAMtools v1.11 ^43^. The reads used to construct the first version of the *M. capitata* reference genome assembly (BioProject: PRJNA509219) ^44^ were downloaded from NCBI, with the PacBio long-reads aligned against the reference genome using minimap2 v2.20 ^45^, and the Illumina short-reads trimmed using Trimmomatic v0.39 (“PE ILLUMINACLIP:adapters.fa:2:30:10 SLIDINGWINDOW:4:5 LEADING:5 TRAILING:5 MINLEN:25”) ^46^ and aligned against the genome using Bowtie2 v2.4.4 (“--very-sensitive --no-unal”) ^47^. The resulting BAM files were coordinate sorted using SAMtools v1.11. SAMtools was used to index each file before being loaded into the Integrative Genomics Viewer (IGV) v2.12.0 ^48^ along with the gene model of each putative biomarker. Each biomarker was then manually checked, ensuring that DNA and RNA reads supported the gene model, that there were no complex splice isoforms, and that the intron/exon pattern for each gene appeared to be supported by the available RNA-seq evidence. Where obvious issues occurred, such as overextended 5-prime start codons, they were manually adjusted to match the supporting evidence, as was the case for multiple targets of interest in the pathway. BLASTp v2.13.0+ ^49^ was used to compare each selected biomarker’s protein sequence against all proteins in the reference genome. The resulting non-self-hits were noted and used as evidence for selection of the best candidate biomarker for mAB production; proteins with high percent ID hits were assumed to have a higher likelihood of cross-reacting, thus were considered a less desirable biomarker than genes without such hits.

### Antibody development

Seven markers that were differentially expressed during heat treatment conditions and with viable antigen targets were chosen for pAB development (GNMT, GRB10, HPPD, NNT, OAS1, RAN, and PAH). However, HPPD was the only marker to progress through full pAB and mAB development by ABclonal, with the same pAB development protocol for each marker. A 5’ end shortened HPPD peptide sequence (385 AA) was used to generate a transmembrane region prediction using DeepTMHMM ^50^ and to determine the conserved regions of the peptide though the conserved domain database (CDD), using a 10^-5^ *e*-value cutoff ^51^. Due to an overextended 5’ region and the active site location in the CDD search, a shortened region (AA180-310) was chosen for antibody production. A BLAST search using the full-length peptide sequence (428 AA) was done and the top 20 hits within the Scleractinia order were aligned and used for the construction of an unrooted phylogenetic tree using IQ-TREE 1.6.12 ^52^ and the JTT+G4 model of evolution. Branch support was estimated using ultrafast bootstrap (1,000 replicates). Antigens with the *M. capitata* coral-specific HPPD sequence were produced using gene synthesis and an ABclonal proprietary expression vector in *Escherichia coli*. Antigens contained a N-His tag and were purified by ABclonal using SDS-PAGE and placed in Tris-NaCl buffer for delivery. Polyclonal antibodies raised against HPPD were then produced. Five mice per biomarker were injected subcutaneously with 100µg of immunogen, along with complete Freund’s adjuvant, with 10-15µl of blood collected beforehand. This injection process was repeated after 14, 28, 42, and 56 days for a total of five injections. Two more samples of blood were collected on days 49 and 63 to be tested for reactivity with antigen through an enzyme-linked immunosorbent assay (ELISA) using the produced coral specific antigens. The antigens were incubated overnight at 4 at 1µg/ml and 100µl/well with 200µl/well of blocking buffer incubated for 2h at 37, followed by the mouse antiserum at 100µl/well for 1h at 37. The secondary antibody, HRP goat anti-mouse IgG which is Fcγ specific (Jackson ImmunoResearch 115-035-071) was incubated at a 1:10,000 dilution for 50min at 37. The 3,3’,5,5’-tetramethylbenzidine (TMB) substrate was added at 100 µl/well and incubated for 6 min at 37 and the plate was read at an absorption of OD_450-620_. The optical density (OD) readings for every mouse were compared to a negative control of the mouse serum, pre-immunization, as well as a blank using only antibody dilution buffer. The mouse with the highest OD readings and therefore most sensitivity to the antigen was chosen to move forward with mAB production and injected with 100µg of immunogen intravenously. The mouse was sacrificed four days later for the collection of the spleen and serum for subsequent B cell fusion with myeloma cells (SP2/0) for hybridoma production.

Hypoxanthine-aminopterin-thymidine (HAT) medium screening was used to isolate successfully fused hybridomas, and screening was performed utilizing the ELISA method and the coral-specific produced HPPD antigen (180-310aa his-tag), which was coated at 1µg/ml with 25µl/well. The wells were then blocked with 50µl/well of blocking buffer and incubated for 2h at 37 before the cell supernatant was added at 25µl/well and incubated for 1h at 37. A peroxidase-conjugated goat anti-mouse IgG (Jackson ImmunoResearch, 115-035-003) secondary antibody was added at a 1:10,000 dilution and incubated for 1h at 37 before TMB substrate (Thermo Fisher, 34029) was added at a 1:5 dilution with 25µl/well and incubated at 37. The readout was recorded at OD_450-620_ with the antiserum of a mouse after final boost immunization at a 1:1000 dilution as a positive control and an equal volume mix of pre-immunization serum mixed with the final boost serum at a 1:1000 dilution used as a negative control. This process was repeated until cell lines were determined to remain stable and maintain reactivity and antibody production. The isotype of the produced mABs were determined for every cell line using an ELISA with the same protocol as above, testing the use of 7 different secondary antibodies: goat anti-mouse IgG1/2a2b/2c/3-HRP, goat anti-mouse IgA/M-HRP, and goat anti-mouse kappa/lambda-HRP at 1:5000∼1:15,000 dilutions with peroxidase-conjugated goat anti-mouse IgG (H+L) used as a positive control. The isotype was determined based on the highest reactivity or highest OD value corresponding to the secondary antibody used. Multiple HPPD antibody producing hybridoma lines were sent to Rutgers to identify those with the highest specificity to coral protein extracts through dot blot analysis. The cell line with the highest reactivity was chosen as the best producer for HPPD mABs and continued into LFA development.

### Selection of hybridoma cell lines for monoclonal antibody development

The HPPD hybridoma mouse cell lines were tested for sensitivity to coral protein extracts using a dot blot assay (adapted from Fenoll et al., 1997. Tris-buffered saline (TBS) buffer, tris-buffered saline with Tween-20 (TBS-T) buffer, and a blocking buffer consisting of 5% bovine serum albumin (BSA) in TBS-T were prepared, with the last buffer preparation occurring the day of the assay. To test hybridoma cell line antibody reaction against *M. capitata* HPPD, 3µl of 2mg/mL coral protein lysates were loaded onto the membrane using a Bio-Dot Microfiltration System (Hercules, California) to ensure even spread of samples. Following a 15min incubation at room temperature the samples were allowed to flow through, and the membrane was incubated in blocking buffer for an additional 15min. The membrane was washed three times with TBS-T for 10min. Each hybridoma cell line extract was applied to a sample well on the vacuum manifold at a dilution of 1:1000. After washing three times with TBS-T for 10min, a secondary antibody (goat anti-mouse IgG [H+L]) was diluted 1:5000 and incubated for 1h at room temperature under gentle agitation. Finally, the membrane was washed with TBS-T, this time for 3 repeats of 10min followed by one 5min wash and removed from the vacuum manifold. During the last wash step, 1ml of the Novex ECL (Thermo Fisher, WP20005) working solution was prepared and slowly pipetted onto the membrane for even coverage throughout. After 1min of incubation, the membrane was imaged using the Invitrogen iBright 1500, with the machine providing absorbance values to correspond to sensitivity levels. The 10 lines with the highest reactivities based on absorbance values were chosen for further validation from AB-Clonal.

### Western blot analysis

Western blot analysis was utilized throughout the antibody and LFA development process to assess specificity of antibodies produced by ABclonal, and to provide a gold standard comparison of HPPD detection for the LFAs. RIPA buffer was prepared for sample dilutions, the same lysis solution as used for protein extractions, and samples were diluted to the same relative concentration, 1.04 mg/ml. Samples were then prepared with loading buffer prepared day of consisting of diluted 2x protein loading buffer (LICORbio, 928-40004), 5% 2-mercaptoethanol by volume, and ultrapure water. Samples, along with MagicMark XP western protein standard (Invitrogen, LC5602), a β-actin control sample for size comparison, and Novex sharp pre-stained protein standard (Invitrogen, LC5800), were loaded into precast 10cmx8cm and 4-12% Bis-tris polyacrylamide gels, (Genscript, M41210). The gels were run using Tris-MOPS-SDS running buffer (GenScript, M00138) in a Bio-Rad electrophoresis system. The gels were transferred to Trans-Blot Turbo mini 0.2µm nitrocellulose membranes (BioRad, 1704158) using the Trans-Blot Turbo transfer system (BioRad, 1704150). The membrane was blocked using 10ml of wash buffer, consisting of intercept PBS blocking buffer (LICORbio, 927-70001) with 1% Tween-20, three times for 5min each, decanting the wash buffer between each wash. During this time, the custom mouse pAB or mAB HPPD primary antibodies were prepared 1:1000 in wash buffer. The primary antibody solution was incubated for 2h at room temperature before removal. The secondary antibody, IRDye 800CW conjugated goat anti-mouse IgG (LICORbio, 926-32210), was incubated for 1h at room temperature under gentle agitation before washing three times with 1x PBST for 5min each. The membrane was imaged using a BioRad ChemiDoc XRS+ imager.

For the final western blot to test HPPD concentrations in different coral species and treatments, a similar procedure was followed but adjusted for a chemiluminescent readout rather than infrared dye. Coral extracts were diluted to the same total protein concentration as the least concentrated sample using RIPA buffer then prepared and loaded in the same way as the previous western blot protocol, excluding the Novex standard. The same procedure again was used for nitrocellulose membrane transfer, blocking, and primary antibody incubation; with the final ABclonal produced mAB antibody at 1:1000 in wash buffer for 1h at room temperature under gentle agitation. The primary antibody solution was removed, and the membrane was washed three times with 1x PBST for 5 min each wash before incubation for 1h at room temperature under gentile agitation with the secondary antibody solution, HRP goat anti-mouse IgG (BioRad, 5178-2504) at 1:5000 in 1x PBST. The secondary antibody solution was removed, and the membrane was again washed three times with 1x PBST for 5min each time. WesternSure premium chemiluminescent substrate (LICORbio, 926-95000) working solution was prepared according to the manufacturer’s instructions and incubated on the membrane for 5 min at room temperature before draining and imaging of the membrane using a BioRad ChemiDoc XRS+ imager.

### Lateral flow assay (LFA) development and deployment

In work led by partner Millipore-Sigma, the custom HPPD mAB and antigen produced by ABclonal were utilized to develop a coral specific LFA. Half-stick assays with 25mm long Hi-Flow Plus membranes with a 90sec per 4cm capillary flow rate were coated at 1µl/cm with goat anti-mouse IgG (Sigma, M8890) at 1 mg/ml or 0.5 µg per half stick for the control line. The same half stick tests were then coated with HPPD peptide at 1mg/ml for a total of 0.5µg per half stick for the test line. The top of the half stick tests contained a 0.83mm thick cellulose absorbent pad. The HPPD mABs were covalently conjugated to Estapor Red Intense Beads at two concentrations. These labeled conjugate antibodies were produced at 12.5x (10µg of antibody / mg of beads) and 1x (20µg of antibody / mg of beads) concentrations, the former stored in 50mM Tris and 0.5% casein blocking buffer at pH 8 and the latter diluted in 10mM Tris, 1% Tween, 0.75% BSA, at pH 8.2; and shipped to Rutgers. Conjugate buffer was 10mM Tris, 1% Tween, and 0.75% BSA at pH 8.2 and sample buffer consisting of 50mM Tris, 0.5% casein, 0.5% polyvinylpyrrolidone (PVP), 10% sucrose, and 2.5% Trehalose at pH 8 were prepared by Millipore-Sigma and sent to Rutgers for testing.

Initial testing began with validation of conjugate binding to both the LFA strip and HPPD peptide used in the production of the prototype. If using the 12.5x conjugate, it was first diluted 1:12.5 in the 10mM Tris-conjugate buffer, if using the 1x conjugate, this step was skipped. Both concentrations of conjugates were used with no antigen in the sample buffer, as well as 1500 ng/strip. The next tests focused on recreating the dose response curve that the development team produced by diluting the HPPD screening antigen in ten-fold dilutions using sample buffer, 1500-0 ng/strip of HPPD antigen. 15µl of the sample dilution and 28µl of the conjugate dilution were mixed in a 0.2ml PCR tube and spun lightly to remove any bubbles if necessary. The sample-conjugate mixture was transferred to a 96 well plate and 40µl of only the 10mM Tris buffer was placed in the next well. A strip was carefully placed membrane first into the sample well and was left to incubate until the entirety of the liquid in the well was adsorbed into the strip. The strip was then moved to the well of only conjugate buffer and again to left to incubate until the well had no residual buffer remaining. The strips were then all removed and photographed for analysis with ImageJ ^54^, using the gel analysis tool for relative band intensity measurements. The calculated optical densities were correlated with relative HPPD concentration in samples. This process was repeated for all additional LFA tests with coral extracts, ensuring that all samples were diluted to the same total protein concentration, 2.09 mg/ml.

## Results

### Identification of potential biomarkers and stress response pathways of interest

The initial multiomic work done in Hawaii ^37–39^ with *M. capitata* demonstrated sufficient thermal stress to cause bleaching using color score analysis (i.e., loss of algal pigmentation by corals). From the comparison of thermally stressed and ambient coral samples, differentially expressed proteins were identified (GNMT, PAH, HPPD, OAS1, HGD, ApoLp-III, GRB10, NNT, RAN, AAAD, DARK1, DARK2, and IDH), some of which are shown in **Figure 1S**. Closer investigation of candidate genes revealed multiple factors that limited their utility as biomarkers for the development of pABs and mABs. Some differentially expressed proteins were downregulated, such as GRB10-interacting GYF protein 2 (GRB10) and arylacetamide deacetylase (AAAD) and thus were not favored as biomarkers of stress. Multiple highly upregulated proteins were “dark”: i.e., had no annotatable function, and were eliminated as potential biomarkers (DARK1 and DARK2). Other proteins such as phenylalanine-4-hydroxylase (PAH), apoliphophorin (ApoLp-III), isocitrate dehydrogenase [NADP] (IDH), and AAAD had closely related homologs to other *M. capitata* proteins. GTP-binding nuclear protein (RAN) also had similarity to a number of other *M. capitata* proteins, but with lower similarity (<40%). Other issues such as alternative splicing or unclear open reading frames were present in PAH, ApoLp-III, homogentisate 1,2-dioxygenase (HGD), and 2’ 5’-oligoadenylate synthetase (OAS1). However, glycine N-methyltransferase (GNMT), NAD(P) transhydrogenase (NNT), and 4-hydroxyphenylpyruvate dioxygenase (HPPD) had no identified homologs within the *M. capitata* species or alternative splicing issues. Despite partial limitation for antibody development in some, seven potential candidates for biomarker development (GNMT, GRB10, HPPD, NNT, OAS1, RAN, and PAH) were chosen to move forward for potential toolkit development.

Many biomarkers of interest were found to be involved in the phenylalanine hydroxylation and tyrosine degradation pathways, shown in **Figure 2A**. PAH, HPPD, and HGD were all identified as potential biomarkers due to their higher relative proteomic abundance under heat stress conditions compared to ambient temperature (**Figures 2B-D**). PAH had a log_2_-fold change of 3.53 during T3, or at the onset of bleaching, followed by HPPD which increased by 1.62 log_2_-fold, and lastly, HGD increased by 1.25 log_2_-fold. These proteins are involved with conserved energy deprivation responses in animals ^55^. Phenylalanine plus tetrahydrobiopterin (BH) in the presence of oxygen is oxidized to dihydrobiopterin (BH) by PAH, generating L-tyrosine, and water. Once tyrosine is formed, it can be catabolized into fumarate, a TCA cycle intermediate, and acetoacetate, a ketone body precursor, as shown in **Figure 2A**. Metabolite Annotation and Gene Integration (MAGI) ^56^ analysis of the *M. capitata* gene inventory and previously collected metabolomic data from the same Hawaiian coral experiment scored three metabolites in the degradation pathway: L-phenylalanine, 4a-hydroxy-tetrahydropterin, and L-tyrosine. All three metabolites had values of 10 or greater, indicating a strong confidence in their expression (**Figure 2E**).

### Antigen selection in a broader context

Internal bioinformatic assessments done by ABclonal determined prime antigen targets based on factors for optimal antibody development. These analyses were done based on the sequences identified in the multiomic analyses of the Hawaiian coral work. An example analysis for the HPPD protein (Montipora_capitata_KBHIv3_RNAseq.g11565.t1) was performed based on increased relative expression levels in both protein abundance and transcripts per million (TPM) for the heat-treated samples for all three sampled timepoints (**Figure 3A**). The heat stressed TPMs were higher than wild populations in all proteomic timepoints, but only at TP3 and TP5 for the transcriptomic layer. For optimal antibody production; high protein sequence specificity, high sequence conservation between species of coral, a lack of posttranslational modifications, presence of conserved domains, lack of transmembrane domains or structures, suitable epitope linearity, hydrophobicity, immunogenicity, and epitope exposure requirements were considered. HPPD had a low likelihood of nonspecific antibody binding based on no shared sequence identities to other proteins and no posttranslational modifications or transmembrane domains (**Figure 3B**). An unrooted phylogeny tree for a 428 amino acid length segment of HPPD is shown in **Figure 2S** that confirms no presence of multiple copies for the HPPD gene. HPPD is highly conserved with the full-length peptide only containing specific hits to other HPPD proteins, with non-specific hits to the vicinal oxygen chelate (VOC) superfamily, a broad category of metalloenzymes which includes HPPD (**Figure 3C**). Due to an overextended 5’ region and indicated active site, the development of the antibody was based on the shortened AA180-310 peptide fragment rather than the full 385AA peptide. This assessment was completed for the remainder of the seven potential biomarkers of interest for optimized antibody development.

**Figure 3.**
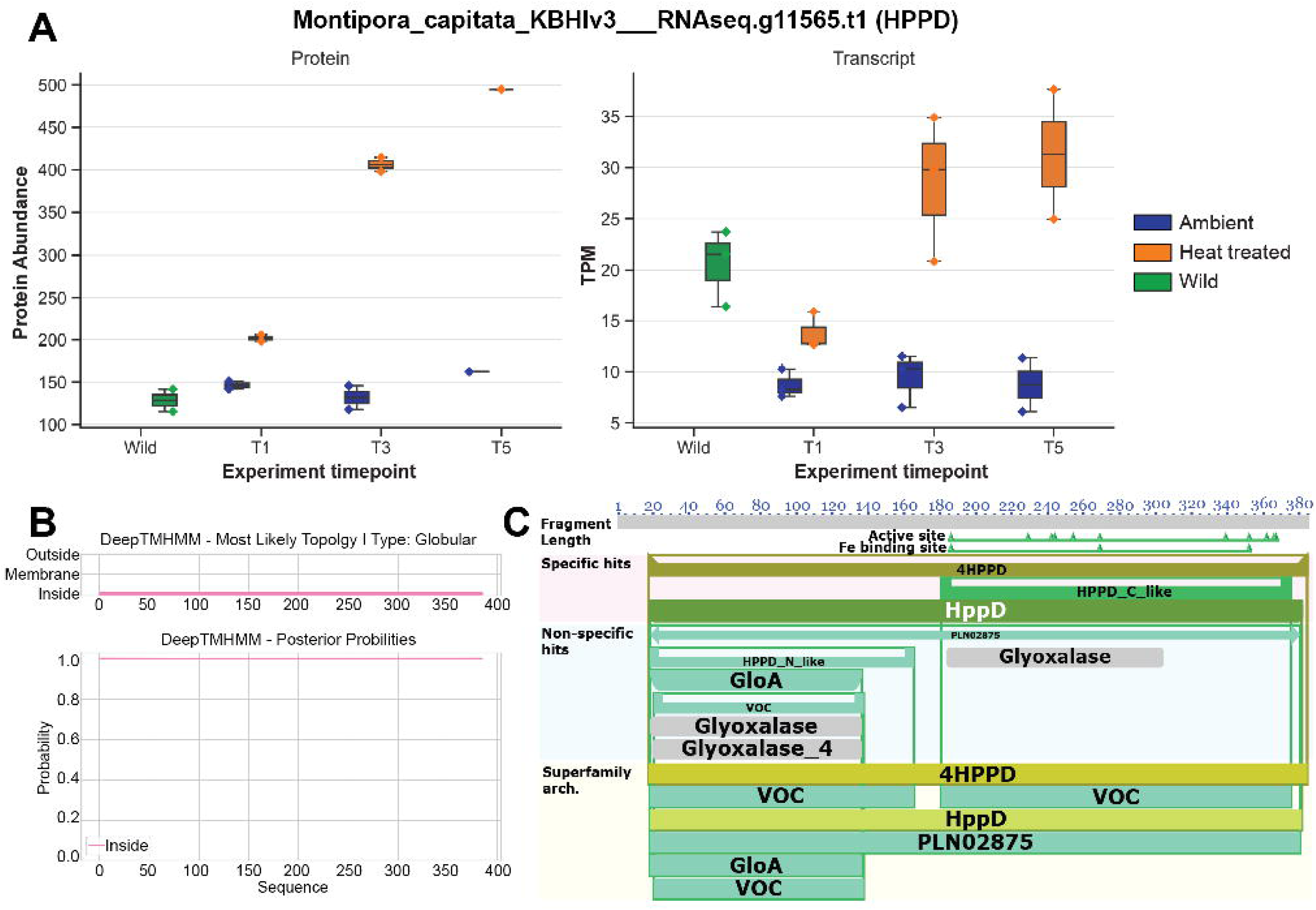
Characteristics of 4-hydroxyphenylpyruvate dioxygenase (HPPD) for biomarker selection. A) Comparison of protein abundance (left) and transcripts per million (TPM; right) of the HPPD gene (Montipora_capitata_KBHIv3_RNAseq.g11565.t1) in ambient or heat-treated *M. capitata* coral tank samples for the three time points (TP1, TP3, and TP5) and a wild control. B) Transmembrane region prediction using DeepTMHMM of the full peptide sequence identified for HPPD. C) Conserved regions of the same full-length peptide, highlighting specific, nonspecific, and superfamily regions with 10^-5^ *e*-value cutoff, using CDSearch.

### Antibody development and testing

Coral-specific antibody trials began with the development of seven custom pABs by ABclonal, raised against coral peptide antigens and screened for activity. Two markers, RAN and NNT, resulted in low yields after the final immunization during pAB development and thus did not have final products to test for activity and were eliminated as potential biomarkers for mass production. The GRB10 protein was also excluded from further development as it is down regulated during stress, and only upregulated proteins were chosen to continue onto assay development. The remaining four candidates that underwent pAB development were screened for activity after production, shown in **Figure 4A**. Based on the internal ABclonal antigen selection process and strong band formation in the custom pAB western blot, HPPD was chosen as the marker to move forward with for future assay development.

**Figure 4.**
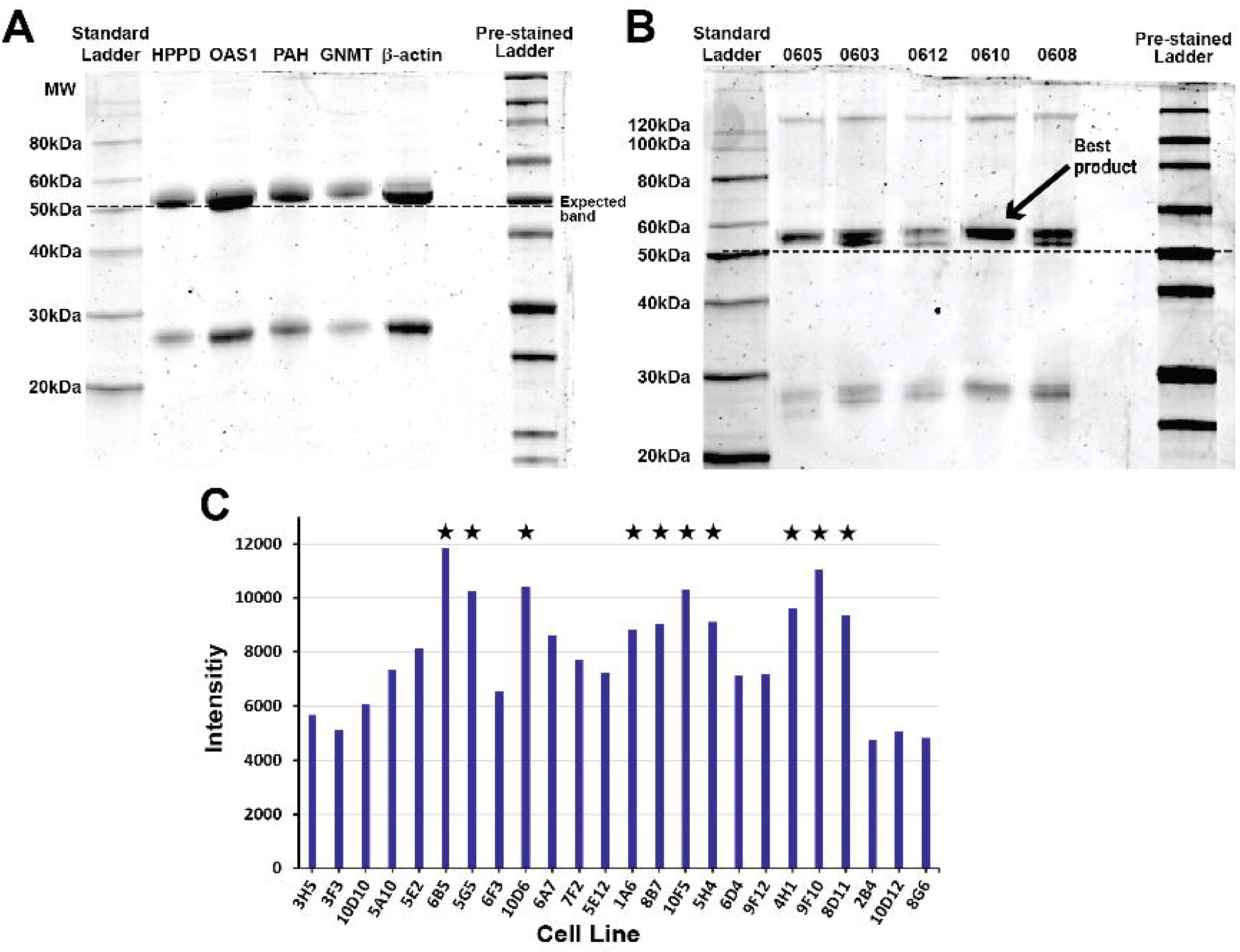
Western blot and dot blot assay results during the HPPD antibody development process. A) Western blot assay of coral-raised pABs against their corresponding screening antigens, both produced by ABclonal. B) Western blot assay using different coral-raised mAB clones against the same HPPD screening antigen, produced by ABclonal. The clone with the highest intensity band (0610) was chosen to move forward for cell line development, indicated by the arrow and best product label. C) Dot blot assay intensities, calculated internally by Invitrogen iBright 1500, of 24 HPPD mAB-producing cell lines created by ABclonal against extracted *M. capitata* coral lysate. The higher intensities or absorbance value correspond to higher relative binding efficiency. The ten cell lines with the highest binding efficiencies that were chosen to move forward for further processing are noted with a star.

Multiple mAB clones were produced by ABclonal and sent along with the screening antigens. Thus, another western blot was done to determine the sensitivity of each mAB clone. The mAB clone 0610 contained the strongest intensity and band formation (**Figure 4B**) and was chosen to move forward for mass production. B cells from this clone producing mouse were hybridized to myeloma cells and 40 mAB producing hybridoma cell lines were tested for viability with extracted coral proteins compared to the previously tested manufactured screening antigen. Of the 24 lines tested (**Figure 4C**), the top ten were chosen for further analysis, with cell lines 9F10 and 6B5 containing the two highest absorbance values, corresponding to the highest binding efficiencies, with signal intensities of 11,100 and 11,900 respectively.

### Lateral flow assay development and testing

After a mAB hybridoma cell line was chosen, 6B5, an agreement with Millipore-Sigma was reached for the creation of a prototype LFA which incorporated the custom coral HPPD mAB. The custom mAB was covalently labeled with Estapor red beads, to create a conjugate detection system for visual readout. The LFA prototype (**Figure 5A**) utilizes a competitive binding assay, in which binding to antigen in the sample does not allow for binding to the target HPPD antigen coated onto the strip membrane where the test line is shown. Thus, the strongest bands will contain the least amount of target peptide, because greater amounts of free conjugate in solution can bind to the test line antigen. An anti-mouse IgG antibody was also coated onto the control line to bind to the Fc region of the conjugate and ensure proper assay operation and sample flowthrough. The team at Millipore-Sigma produced a dose response curve (**Figure 5B**) in which concentrations of HPPD screening peptide in 10-fold dilutions ranging from 1500ng/strip to 0ng/strip were tested in duplicate. The values below the test line on each strip representing the ratio of band optical density relative to the least optically dense band as a proxy for HPPD concentration. The band intensities followed the general trend of increasing as the concentration of HPPD screening peptide decreased.

**Figure 5.**
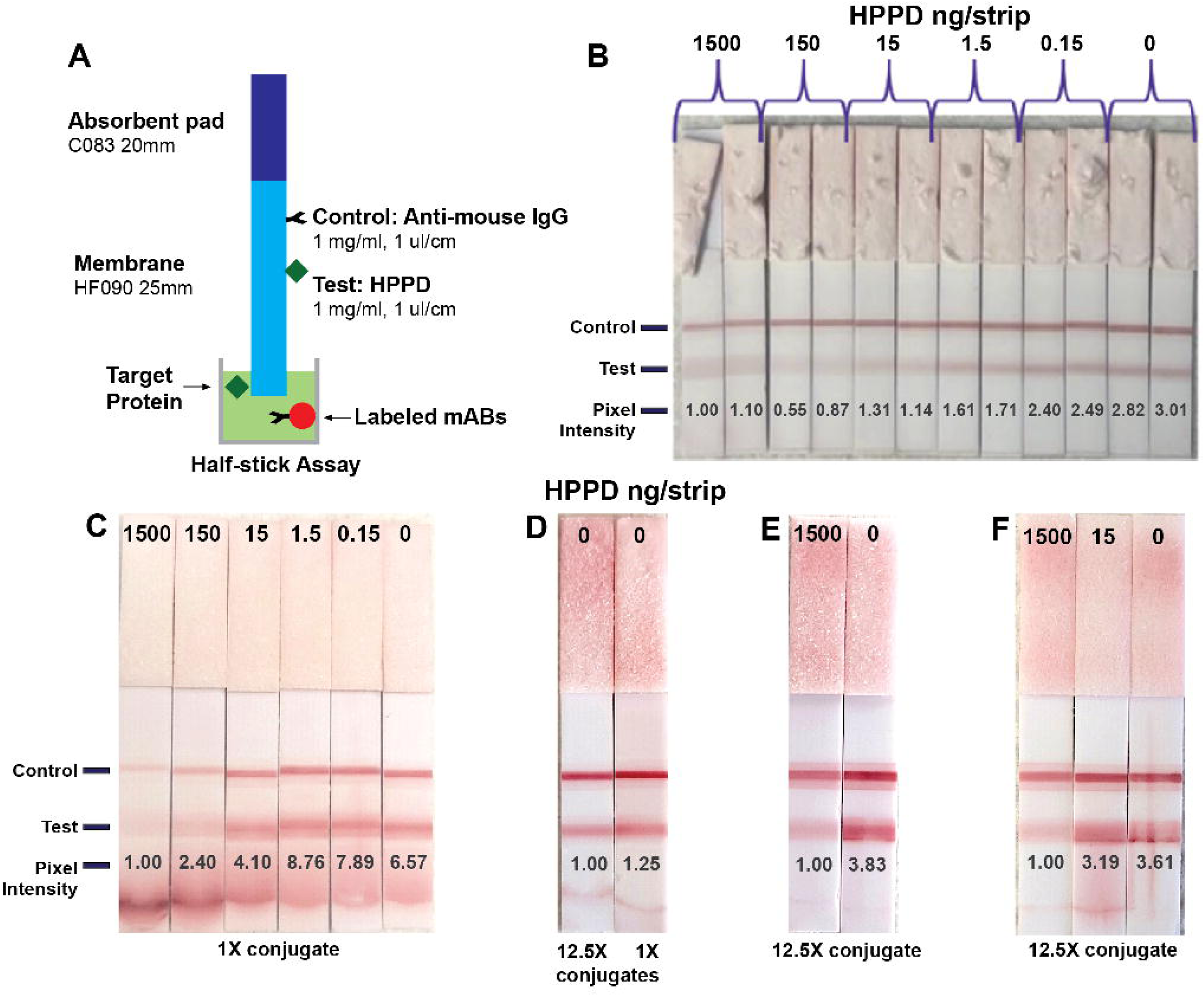
HPPD Lateral Flow Assay design and validation. A) Schematic of coral HPPD LFA half stick developed by Millipore-Sigma using a competitive antibody assay design. The top band in each strip is the control band, which should appear in every operational test, and the bottom band is the sample test band, in which a more visible band corresponds to less concentration of HPPD in the sample, resulting in the test line being strongest when no target protein is present in the sample and weakest when the HPPD saturates the immobilized HPPD-binding mAB. B) Results of a LFA dose response trial, performed in duplicate, completed by Millipore-Sigma team using synthesized HPPD antigen. The concentrations of peptide are listed above the strips in ng/strip with the values below the test line on each strip representing the normalized pixel intensity of each test band relative to the least optically dense band, represented with a ratio of 1.00. C) Trial dose response trial of HPPD antigen, in which the red Estapor bead conjugate clogs on the bottom of the membrane, with test band pixel intensities below the test line calculated relative to the least optically dense test line. D) LFA tests after sonication of the conjugate solution, which improved the issue of the conjugate clogging on the membrane with no antigen control added; this analysis does show slight variability in band intensity between the two conjugate solutions with the same concentration of HPPD. E-F) Two separate LFA trials using HPPD antigen diluted to 1500 and 15ng/strip or no sample added after sonication of the 12.5X Estapor conjugate, with test band intensities calculated relative to the least optically dense test line.

We also generated a dose response curve (**Figure 5C**), to prove that we could recapitulate the Millipore-Sigma results in our lab. This analysis showed increased band intensity with decreasing HPPD peptide concentration for the highest four concentrations of HPPD peptide. However, the two least concentrated HPPD samples, which would be expected to contain the highest band intensities, had band intensities lower than the 1.50 ng/strip sample. Issues of conjugate clumping and lack of flow throughout the strips also became prominent, seen by the appearance of a “third band” below the test band and smearing of the conjugate throughout the membrane. This issue was addressed through increased sonication of the conjugate before assay preparation to ensure homogenization of the conjugate solution and proper flow through of the conjugate through the membrane to the test and control coated strips and up to the absorbance pad. Both labeled conjugates prepared by Millipore-Sigma, 12.5x and 1x, were sonicated and run through the strip tests (**Figure 5D**) without any HPPD antigen and both conjugate solutions were seen to flow through the half strip tests with increased efficiency. It was noted that the two conjugates did not share the same band intensity despite both containing no HPPD in the sample, with the 1x conjugate test band 1.25x more intense than that of the 12.5x conjugate, demonstrating potential variability within the reagents that can affect test readout. Additional tests (**Figures 5E-F**) with one or two concentrations of HPPD screening peptide within the dose response concentrations were also performed, in which the band intensity was seen to increase in the least concentrated samples, as expected, with minimized but not completely resolved issues of conjugate clumping, as seen in the streaks apparent throughout the membrane for 0 ng/strip of HPPD and the appearance of a slight “third band” for 15ng/strip of HPPD in **Figure 5F**.

Due to the limited number of prototype strips available, coral protein extract trials began shortly after. The first coral trial utilized total undiluted protein extract from *Montipora digitata* (“Md” in **Figure 6A**). The sample also contained clumping of the conjugate at the bottom of the test strip, with little flow upwards to the membrane, even after sonication of the conjugate, which was seen to improve this issue in the screening peptide trials. Due to limitations in the quantity of available protein extracts from the initial *M. digitata* sample and desire to expand the utility of the test to multiple species, the subsequent LFA tests utilized coral protein extracts from three *Acropora* species (*A. youngei* – “Ay”, *A. muricata* -“Am”, and *A. tenuis* -“At”). The need for dilution of the total coral protein extracts was noted, with an attempt to determine the typical working range of total coral protein dilutions that could be run on the prototypes. Several trials were completed with a series of dilutions between 1-1:100 of total coral protein from a heat-treated *A. tenuis* sample, which demonstrated a clear band intensity gradient based on dilution and increasing band intensities at higher dilutions (**Figure 6B**). From these trials, an optimal working range for coral protein extracts that produce visible results with minimal conjugate clumping or slow flowthrough was determined to be optimal between 1:25-1:100. Again, the undiluted sample (dilution 1 in **Figure 6B**) contained clumping or slow flow-through in the buffers that resulted in a third band formation, as seen in the previous *M. digitata* sample lysate.

**Figure 6.**
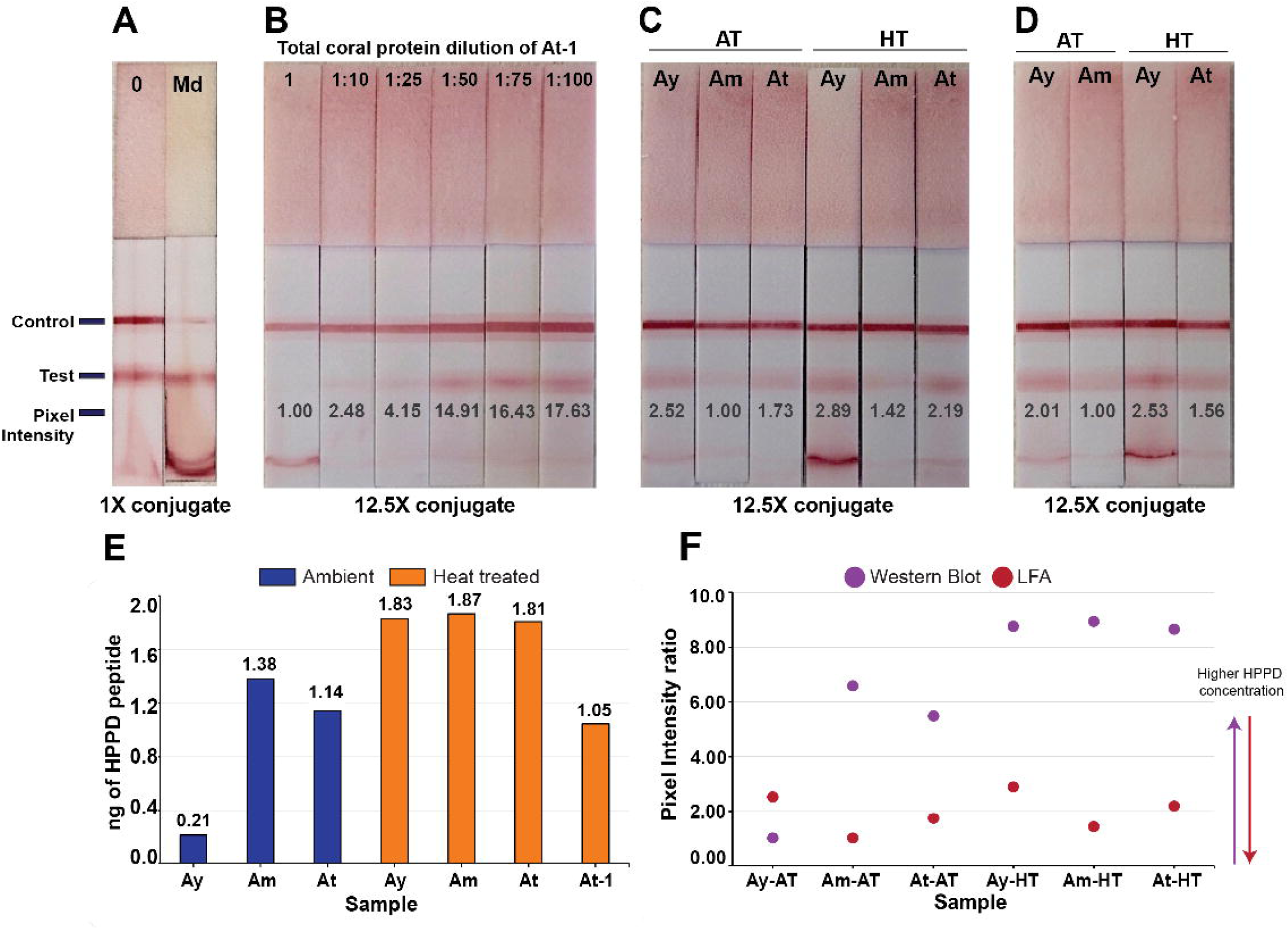
Coral protein extract LFA trials and dilutions with Western Blot analysis quantification. A) LFA trial using undiluted total protein extract from a non-heat stressed sample of *M. digitata* (Md), of unknown concentration. B) LFA dose response of diluted heat stressed *Acropora tenuis* (At-1) total protein extract whereby the sample dilutions are labeled at the top of the strips. 1 represents undiluted total protein extract, followed by the corresponding dilutions of the whole protein extract into LFA running buffer. The test band pixel intensities, labeled below the test bands, were calculated relative to the least optically dense strip. C) LFA comparison of three *Acropora* coral species: *A. youngei* (Ay), *A. muricata* (Am), and *A. tenuis* (At) that were kept either at ambient temperature (AT; 25.7) or high temperature (HT; 33.3) for one week after tank acclimation. All samples were quantified and diluted to the same total protein concentration, 2.09 mg/ml, with relative test band pixel intensities labeled. D) A second LFA trial of the same total protein dilutions as C, with their relative test band pixel intensities. Both *A. youngei* treatments were repeated, but only the ambient temperature *A. muricata* and heat-treated *A. tenuis* sample were repeated, due to resource constraints. E) Western blot peptide quantification for the same *Acropora* species samples. Relative band intensities were compared to known HPPD antigen concentrations at 1:2500 (P-2.5k) and 1:10,000 (P-10k) dilutions. F) Comparison of test band normalized pixel intensity ratios for C and E *Acropora* samples. LFA pixel intensities are represented by red dots, while western blot assay pixel intensities are represented by purple dots. Pixel intensities for both methods are not quantitative but relative intensities and relative concentration of HPPD increases in the direction of the arrow corresponding to each sample color.

After determining a working range of total coral protein dilutions, trials involving all three species and two experimental conditions, ambient temperature (AT) and high temperature (HT), proceeded (**Figures 6C-D**) with samples diluted to the same total protein concentration. Inherent levels of HPPD present in ambient temperature coral samples were seen to vary, with *A. muricata* showing the weakest band intensity, 1.00, and therefore highest HPPD concentration. The opposite was true for the *A. youngei* sample, with a band intensity ratio of 2.52 (**Figure 6C**). The same trend was seen in the heat-treated samples, with *A. muricata* again having the weakest band intensity, and therefore highest concentration of HPPD. Band intensities appeared stronger in the test band for all 3 species in the heat-treated group, which corresponds to less HPPD present in the samples, differing from expectations. Notably, there was strong clumping in the conjugate for the heat-treated *A. youngei* sample. The same samples were rerun on new test strips (**Figure 6D**), with a limitation of only four of the six samples due to resource constraints. The test band intensities followed the same trend as the previous tests, with *A. muricata* having the highest HPPD concentration, followed by the heat-treated *A. tenuis,* ambient temperature *A. youngei*, and finally the heat-treated *A. muricata*, the same trend seen in Figure 5C, showing some reproducibility in the strip tests.

A western blot with a chemiluminescent readout was performed on the same *Acropora* samples (**Figure 6E**) to verify that the relative levels of HPPD detected in the LFA tests were comparable to a gold standard lab method. The quantified concentrations of HPPD in the ambient temperature samples did agree with the results of the LFA strip tests in which *A. muricata* had the highest HPPD concentration, followed by *A. tenuis*, then *A. youngei*. The concentrations of HPPD were similar across all three species, with the first extraction of *A. tenuis* (At-1) containing far less than the other three samples, despite the extraction occurring from the same tissue as the other *A. tenuis* sample (At). Of note however, each heat-treated sample contained a higher relative band pixel intensity compared to its ambient temperature counterpart, which was not reflected in the LFA tests, which would be expected to all have lower band intensities for higher protein concentration (**Figure 6F**).

## Discussion

### What we learned

Multiomics data are often used to identify protein and metabolite biomarkers of coral heat stress ^21,57^. These studies, however, generally end at biomarker discovery and do not progress to the development of practical diagnostic or solution-based tools ^21,22^. The testing and validation phases are the greatest challenge in these workflows. As observed in our analysis of multiple genes and proteins that were upregulated during heat stress ^37,39,58^, upregulation does not necessarily result in viable targets for toolkit development. This is due to factors relating to their protein structure or potential complications with selectivity and specificity in mAB production. Many putative targets, such as IDH, ApoLp-III, PAH, HGD, RAN, and OAS1, that were upregulated during heat stress were not usable as protein biomarkers in *M. capitata* because of the existence of closely related homologs in the genome or alternative splicing that increases the probability of inconsistent or off-target antibody binding. This may result in a lower fold-change biomarker being favored, such as HPPD over PAH, which show 1.25 log_2_-fold and 3.53 log_2_-fold abundance increases in *M. capitata* respectively. In addition, whereas multiomics approaches are extremely data rich, many are not executed at the scale required for population or species level validation of putative biomarkers ^59,60^. This is a core component of human biomarker development ^61^ which has not yet been undertaken for specific coral species. Furthermore, coral species vary in their thermal stress resistance and pathways of regulation during and after heat exposure ^62^. Whereas one biomarker may be a robust indicator of stress increase in one species, there is no guarantee that this result will hold for another species in the same region ^63^. Validation would require species or genotype specific multiomic analyses, with potential analysis using screening tools such as qRT-PCR or photosynthesis measurements, which remain expensive and time consuming.

The major goal of our work was to ensure that the developed tool be useful not only to scientists but also coral practitioners to ensure practical relevance. This required the tool be stable at ambient temperature, be of simple-use design and readout, and low toxicity because many coral practitioners may not have access to refrigeration, costly equipment, or hazardous waste disposal services that are common in lab environments. These constraints led us to choose the LFA, because the strips can be stored at room temperature, comprise non-hazardous materials, do not require extensive training for personnel, and (visual) interpretation does not require specialized equipment.

Our previous Hawaiian *M. capitata* multiomics work provided the foundation for the development of a prototype LFA against a heat stress pathway protein, whose conserved nature increased the likelihood for use in other coral species. We identified 4-hydroxyphenylpyruvate dioxygenase (HPPD) as one of the most promising host (coral) animal-derived biomarkers, based on criteria for suitable antigen developement and pAB trials. The conserved nature of the protein points to a potential for antibody cross-reaction in other species and broader impact multi-species toolkit use. Therefore, HPPD was chosen to raise mAB to create a prototype LFA, in partnership with Millipore-Sigma. By combining coral multiomics research with well-developed point-of-care diagnostics available from the human health field, we attempted to address a major problem facing coral conservation, the lack of timely health data. Whereas initial trials with the HPPD screening peptide and total coral protein dose response curve showed promise, the limited trials with multiple coral species in ambient and heat-stressed conditions did not provide results typical of a gold standard protein detection assay (**Figure 6**). The ratio differences in the LFAs were smaller compared to those of the western blots, indicating less sensitivity or possibly a misestimation of total HPPD contained within the sample. Overall, the gold standard western blot assay method aligned with the ambient temperature sample trends but differed in the heat-treated samples, both in relation to species to species comparisons, as well as their comparison to the ambient temperature samples. Nevertheless, we focused on demonstrating not only the potential and value of a LFA but also the development of a workflow to select and produce coral specific protein-based assays.

### What the future holds

Given that the LFA described here is the first developed to test coral health, there was a need to establish the efficacy and performance of the LFA technology when applied to environmental health biomarkers at different stages of stress. Sensitivity and specificity must allow one to distinguish between two states in which the target of interest may only differ by < 2 log_2_-fold change in protein concentration between ambient and heat-stressed individuals (**Figure 2**). In addition, heterogeneous environmental samples yield a variety of tissue amounts between species or collection method, and the coral sampling may be limited due to government restrictions regarding endangered species and or simply the need to minimize lack of colonies at collection sites in which damage to already stressed continued perturbation and collection would be detrimental to colonies or simply lack of colonies at collection sites. These issues made it necessary for us to use different species to build the tool from those used to test the assay. Many protocols for sample preparation and protein extraction vary and it is still unclear if any interact with the assay in an unexpected manner, with interfering chemical or salt concentrations. Because we encountered issues with liquid flow and “third band” formation in the initial LFA tests, this could be a contributing factor. Different protein extraction methods will need to be tested in the future to address this issue.

Current environmental research largely focuses on acute stress because it generates the most readily measured and strong response, allowing for ease of interpretation. Thermal stress in nature, however, is often a chronic issue and as such, the data needs to be generated under more realistic scenarios to identify the performance of targeted biomarkers over longer periods of exposure or repeated exposures ^64^. This will allow quantification of how much in advance of visual signs of stress these tools are predictive. Rather than focus on thermal stress, we see the development of a coral-specific health diagnostic toolkit pipeline as a strong foundation for the platform to be used for assessing other factors such as disease, for which omics studies and potentially identified biomarkers are increasing ^57^, or reproductive state (e.g., presence/absence of steroid hormones associated with mass spawning) in corals. Both these aspects are critical, not just for local communities who seek to conserve and manage their coral resources, but also for conservationists and coral practitioners to identify diseases or the uncertain reproductive health status of the corals in their culture systems or in the wild. This (near) presence-absence model (similar to SARS-CoV-2 detecting LFAs) may prove more successful for coral LFA use than the relative abundance of a host protein that may be constitutively expressed, upregulated at varying degrees based on species, or have slight protein structure changes in certain species that lower antibody binding efficiency.

In summary, the translation of solutions developed for human health into applications for monitoring marine health face many of the same challenges. The most salient of which is population-level variability and the impact it has on the establishment of tool efficacy. However, in addition to population-level considerations, coral diagnostic development brings an additional species-level variation and therefore any approach that aims to quantify health and reproduction in these systems must be developed with this aspect in mind and account for the genetic and physiological variation between both closely and distantly related individuals. It has not yet been demonstrated that such a robust diagnostic toolkit can be developed for such a broad range of species, particularly given that we expect high levels of population variability reflecting many biological (species, age, life history) and natural (latitude, season) factors. Therefore, we suggest a pivot of focus to a presence/absence model of detection, wherein the host animal may not be the target but rather a causative agent. Regardless, in this study we demonstrate a pipeline in which coral-specific portable diagnostic tools can be developed based on omics-identified proteins or genes of interest. Despite the technical issues, many lessons we learned can be applied to future toolkit development. For the reasons described here, we advocate the development of highly targeted biomarkers for key species and populations in areas of interest to build the database needed to fully optimize and apply the toolkits.

## Acknowledgments

Funding: Primary funding for this study was provided by the m,, and the National Philanthropic Trust (23-7825575). This work was also supported by grants from the National Science Foundation (2128073) and the USDA National Institute of Food and Agriculture Hatch Formula (NJ01180). Contributions: D.B. and T.G.S. conceived the project. T.G.S. and S.N. performed the bioinformatic analyses and charted results. M.J.G. conducted the coral experiment and provided tissues for analysis. E.E.C. and M.A conducted molecular experiments. M.A. and D.B. wrote the article and created the figures with help from all the authors. All authors provided feedback on the manuscript.

## Data Accessibility Statement

Data utilized in this paper has been previously published. Metabolomic data was generated and processed in ^37^ with raw experimental data and analytical code available at https://github.com/hputnam/Coral_Hospital/releases/tag/v1. Transcriptomic data was generated and processed in ^39^ with the raw RNA-seq data available at NCBI BioProject: PRJNA694677. Proteomic data was generated and processed in ^38^ with raw data available at MassIVE: MSV000088443. Processed transcript, protein, and metabolite abundances are available at Zenodo (https://doi.org/10.5281/zenodo.6861688) and the original code is publicly available at https://github.com/TimothyStephens/Montipora_capitata_multi-omics_data_correlation_comparison.

## Benefit Sharing Statement

A research collaboration was developed between Rutgers scientists and Millipore-Sigma to develop the prototype lateral flow assay; the results of this research have been shared with the provider communities and the broader scientific community. This work addresses the health monitoring and conservation of organisms being studied.

---

**Figure 1S. Proteomic and transcriptomic accumulation results for other polyclonal antibody tested biomarkers.** A) Comparison of transcripts per million (TPM) of the OAS1 gene (Montipora_capitata_KBHIv3_RNAseq.g24858.t1) in ambient or high temperature Hawaiian coral experimental tank samples for the three time points (TP1, TP3, and TP5), as well as wild populations, as seen in both proteome (left) and transcriptome (right) analyses. B) Comparison of transcripts per million (TPM) of the PAH gene (Montipora_capitata_KBHIv3_TS.g9863.t1b) in ambient or high temperature Hawaiian coral experimental tank samples for the three time points (TP1, TP3, and TP5), as well as wild populations, as seen in both proteome (left) and transcriptome (right) analyses. C) Comparison of transcripts per million (TPM) of the GNMT gene (Montipora_capitata_KBHIv3_RNAseq.g13283.t1) in ambient or high temperature Hawaiian coral experimental tank samples for the three time points (TP1, TP3, and TP5), as well as wild populations, as seen in both proteome (left) and transcriptome (right) analyses.

**Figure 2S. Unrooted tree of transcriptomic sequence of interest for HPPD.** The aligned sequences, comprising 428 amino acids, of the top 20 BLAST hits to Montipora_capitata_KBHIv3_RNAseq.g11565.t1 in a phylogenetic tree using the JTT+G4 model of evolution. Branch support was estimated using ultrafast bootstrap (1,000 replicates) with branch lengths shown as in the legend.

