## Supplementary figures and images for "A Prototype Lateral Flow Assay for Detecting Thermal Stress in Corals"

### Figure 1S

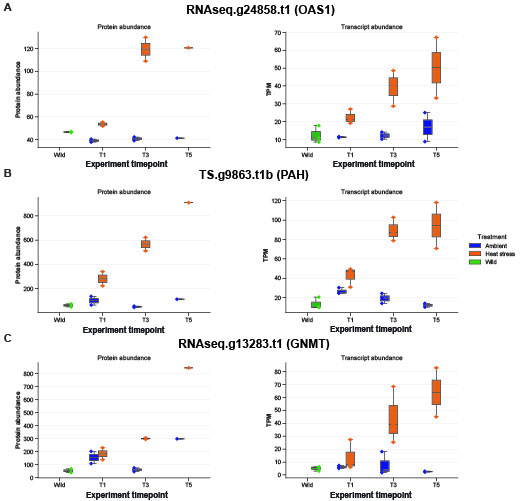

### Figure 2S

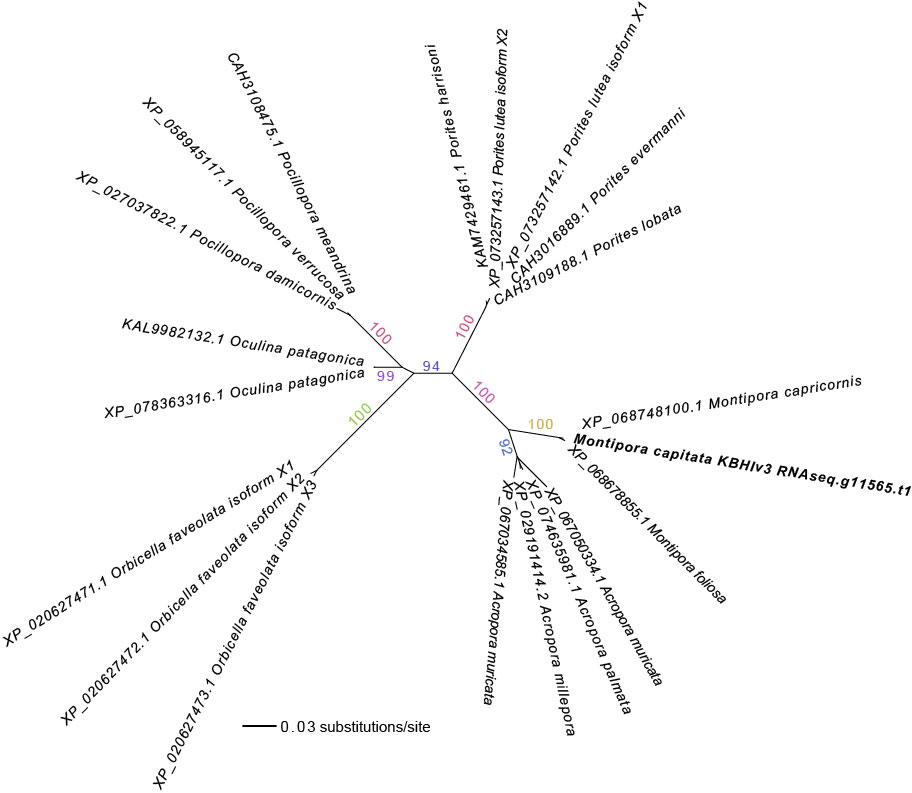
